# A revised, PCR-based MacScore to predict venetoclax sensitivity in AML

**DOI:** 10.64898/2026.12.20.775585

**Authors:** A. Ferrando, C. Panuzzo, C. Fava, R. Vacca, A. Frolli, A. Danzero, B. Yalcin, R. Dessimone, S. Rocco, A. Savi, G. Fornari, J. Umurungi, G. Simonetti, M. Norata, M. Gottardi, M. Rondoni, V. Giudice, G. De Rosa, B. Pergolizzi, D. Cilloni

## Abstract

Venetoclax in combination with hypomethylating agents (HMAs) has revolutionized the treatment of acute myeloid leukemia (AML), particularly in patients unfit for intensive chemotherapy. However, despite initial responses, resistance frequently emerges, both as intrinsic and acquired resistances, preventing durable remissions. This highlights the need for predictive biomarkers to guide treatment selection. Based on the previously described MacScore, which integrates expression of key anti-apoptotic proteins (BCL-2, BCL-xL, and MCL-1) to predict venetoclax response, we propose a revised PCR-based MacScore (rMacScore, rMS) as a rapid and flexible tool to predict patient sensitivity to venetoclax-based regimens. Using AML cell lines with defined sensitivity to venetoclax plus azacitidine, we quantified gene expression by RT-PCR and derived a combinatorial index that strongly correlated with in vitro drug response. This association was further validated using the publicly available BeatAML dataset. To translate these findings, we modelled disease burden by diluting AML cells into healthy PBMCs, demonstrating that rMS accurately discriminates between venetoclax-sensitive and resistant conditions even in clinically relevant settings. Finally, retrospective analysis of primary AML patient samples confirmed the ability of rMS in distinguishing responders from non-responders, as well as anticipating patients’ outcome, supporting its potential clinical applicability as a rapid and accessible PCR-based predictive tool.

## 1. Introduction

Acute Myeloid Leukaemia (AML) is a clonal hematopoietic malignancy characterized by the accumulation and expansion of immature myeloid blasts and impaired normal hematopoiesis, driven by a heterogeneous landscape of genetic and epigenetic alterations [1]. Despite significant advances in molecular diagnostics, risk stratification, and therapeutic strategies, prognosis remains overall poor, particularly in older or comorbid patients who are ineligible for intensive induction chemotherapy [2,3]. For these unfit patients, venetoclax in combination with hypomethylating agents (HMAs) has become the standard of care for AML patients unfit for intensive chemotherapy, representing a major therapeutic advance that significantly improving clinical outcomes [4–6]. Nonetheless, resistance to venetoclax regimens remains a major challenge, arising both from intrinsic resistance and from the emergence of resistant subclones over time, thereby limiting long-term efficacy[7–9]. Given the rapid disease progression observed even among responders (median OS 14.7 months in venetoclax-treated patients in the registrative VIALE-A trial [6]), there is an urgent need for rapid and reliable molecular tools capable of predicting patient susceptibility to venetoclax and guiding therapeutic decision-making before resistance becomes clinically manifest.

Molecular studies have highlighted recurrent features of venetoclax-resistant AML phenotypes, including a shift toward oxidative metabolism, monocytic differentiation, acquisition specific genetic lesions, and dysregulation of BH3-family anti-apoptotic proteins [8,10–13]. Among these, rewiring of anti-apoptotic dependencies has emerged as a particularly quantifiable and clinically actionable feature. In resistant disease, the venetoclax target BCL-2 is frequently downregulated, with concomitant upregulation of alternative anti-apoptotic proteins such as BCL-xL and MCL1, reducing leukemic cell dependence on BCL2 and thereby promoting insensitivity to venetoclax and disease persistence [12,14–16]. This dynamic shift in mitochondrial priming, rather than any single static mutation, appears to be a central determinant of clinical response, underscoring the value of expression-based readouts over genotype alone.

Building on this concept, Waclawiczek et al. described a flow cytometry–based approach to predict venetoclax sensitivity by quantifying the relative abundance of key apoptosis-regulating proteins (BCL-2, BCL-xL, and MCL1), deriving a predictive score from their ratio (MacScore = BCL-2 / [BCL-xL + MCL1]) [14]. This work provided proof-of-concept that a simple, ratio-based readout of anti-apoptotic dependencies can stratify venetoclax sensitivity. However, its reliance on fresh, viable samples, multiparametric flow cytometry expertise, and non-standardized gating strategies limits reproducibility and restricts its broader adoption in routine diagnostic laboratories.

Here, we propose a revised, RT-PCR–based MacScore (rMacScore, rMS) that quantifies transcript levels of *BCL2, BCL2L1* (encoding BCL-xL), and *MCL1* as a faster, more flexible, standardizable, and broadly implementable tool for assessing venetoclax susceptibility in AML, suitable for integration into existing molecular diagnostic workflows.

## 2. Material and Methods

### 2.1 Cell models

Human cell lines used were obtained from ATCC or DSMZ, and have not been cultured for longer than 2 months. K562 (ATCC, CCL-243), THP-1 (ATCC, TIB-202), HL-60 (ATCC, CCL-240), NB-4 (DSMZ, ACC 207), and MV4-11(DSMZ, ACC 102) cells were cultured in RPMI-1640 with glutamine (Aurogene) supplemented with 10% foetal bovine serum (Euroclone), 1% penicillin/streptomycin (Gibco), and were cultivated at 37°C, 5 % CO_2_.

### 2.2 Cell viability assay

To evaluate cell viability, cells were pleated on a 96 wells plate at a density of 30.000 cells/well in 50 µl of complete medium and treated with serial dilutions of drugs in a final volume of 100 µl. After 72 h, 50 µl of 0.1 ng/ml resazurin solution (ThermoFisher) in complete medium was added to each well. A well containing only medium was used as blank. After 3-4 h (according to the cell line), fluorescence was read using a plate reader (excitation 530 nm-emission 590 nm, Envision MLD2105-0020, PerkinElmer). Data were analysed using GraphPad Prism 8. Experiments are performed in triplicates.

### 2.3 Gene expression analysis by RT-PCR

RNA extraction was performed as previously described [17]. Briefly, 1x10^6^ cells were collected, pelleted and resuspended in TriFast (Euroclone), following manufacturer’s instructions. 1 µg on total RNA was retrotranscribed using SensiFAST cDNA Synthesis Kit (Bioline) following manufacturer’s instructions. RT-PCR was performed using SensiFAST SYBR No-ROX Kit (Bioline) on a CFX96 Touch Real-Time PCR Detection System (Biorad) following manufacturer’s instructions. The thermal cycling conditions were as follows: 1 cycle of 95°C for 2 minutes, 44 cycles of 95°C for 5 seconds and 60°C for 30 second with an optical read at the end of each cycle. Then 1 cycle of 95°C for 5 seconds followed by melting curve generation by generating a thermal gradient from 65°C to 95°C, increase of 0.5°C each 5 seconds followed by plate read after each increase Data were analysed using GraphPad Prism 8. A Student’s t-test was used to calculate statistical significance. Experiments are performed in triplicates. Primers used are:

*BCL2* (Fw: CCTGTGGATGACTGAGTACCTGAA, Rev: GGGCCGTACAGTTCCACAAA),

*BCL2L1* (Fw: AATGACCACCTAGAGCCTTGGA, Rev: CTCGGCTGCTGCATTGTTC),

*MCL1* (Fw: CGCTGGAGACCTTACGACG, Rev: TTGATGTCCAGTTTCCGAAGC),

*GUSB* (Fw: CGCTATGGGATTGTGGTCAT, Rev: CATGTGGTGATGCAGAGAAA).

### 2.4 Patients Dataset analysis

Patients’ data were obtained from the BeatAML dataset (https://www.vizome.org/aml2/, [18]).

Only patients with paired RNA-seq dataset and venetoclax *ex vivo* sensitivity were used for this study (n=332). Data were manually downloaded from the portal and analysed using GraphPad Prism 8.

### 2.5 AML patients’ cohort

This was a retrospective study including patients with a diagnosis of AML who received treatment with venetoclax in combination with HMAs. Patients were eligible for inclusion if RNA material obtained at diagnosis from bone marrow aspirate was available for molecular analyses. Clinical, laboratory, cytogenetic, molecular, and treatment-related data were retrospectively collected from medical records. Response to therapy and clinical outcomes were assessed according to ELN criteria. Data were analysed using GraphPad Prism 8. The study was conducted in accordance with the Declaration of Helsinki and approved by the Ethics Committee (see the “Ethics Approval and Patient Consent Statement” section). Written informed consent was obtained from all participants.

## 3 Results

### 3.1 In vitro validation of rMacScore

We first assessed the ability of the rMS to predict venetoclax sensitivity in *in vitro* AML cell line models. Dose–response (IC_50_) assays were performed on a panel of AML cell lines (MV4-11, NB4, HL-60, THP-1, K562) to assess cell susceptibility to venetoclax-based treatment. To mimic clinical conditions, cells were treated with serial dilutions of venetoclax + 5′-azacitidine (ven+aza, 1:3 ratio [19]) for 72 h. Cell viability, assessed by resazurin assay, revealed distinct susceptibility profiles to ven+aza treatment, identifying two groups of cells with divergent drug tolerability: resistant (THP-1, K562; µM range) and sensitive (NB4, HL-60, MV4-11; nM range) (Fig. 1A).

**Figure 1.**
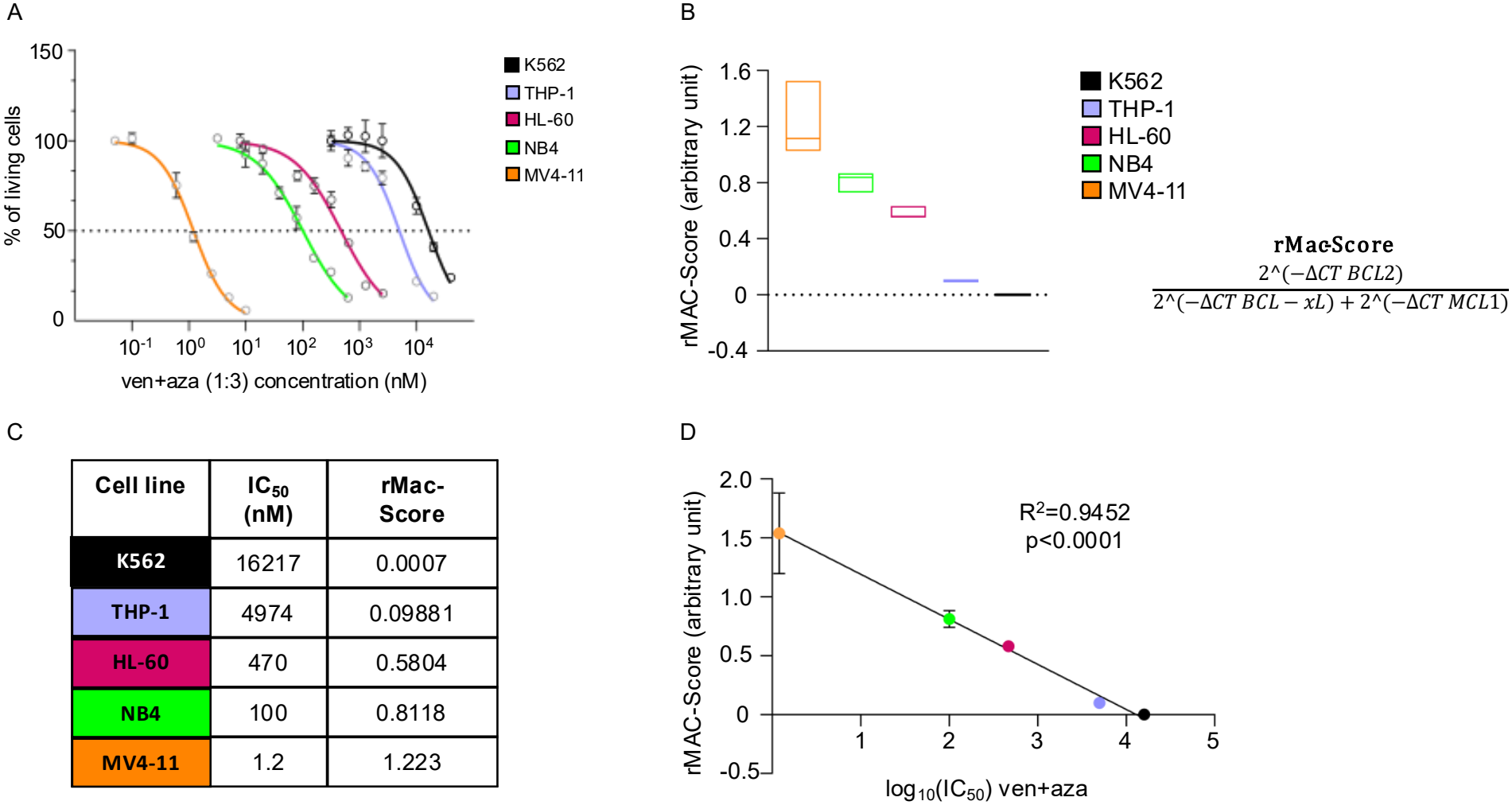
rMacScore validation in *in vitro* AML cell models. A) Dose-response curves of indicated cell lines to reported venetoclax + 5’-azacytidine concentrations (1:3 ratio). B) rMacScore calculated for each cell line analysed. rMacScore formula is reported on the right. C) Summary table reporting IC_50_ values and rMacScore for each cell line. D) Regression analysis for correlation evaluation of log_10_(IC_50_) ven+aza plotted against corresponding rMacScore.

To calculate the rMS, total RNA was extracted from each cell line, reverse-transcribed, and analyzed by RT-PCR for *BCL2*, *BCL2L1* (encoding BCL-xL), and *MCL1* to quantify their relative expression using the 2^(−ΔCT) method. When individual gene expression values were combined into the rMS formula (rMS = *BCL2* / [*BCL2L1* + *MCL1*]), the resulting scores mirrored the sensitivity patterns observed in the IC_50_ assays: sensitive cells displayed higher rMS values (reflecting higher relative *BCL2*), while resistant cells showed decreased rMS values (reflecting increased *BCL2L1* or *MCL1*) (Fig. 1B). Finally, to examine whether rMS values quantitatively correlate with ven+aza sensitivity, log10(IC50) values were plotted against rMS for all tested cell lines. Regression analysis yielded a robust model (R² = 0.95, Pearson p < 0.0001), demonstrating a strong inverse relationship between rMS and *in vitro* ven+aza sensitivity (Fig. 1C, 1D). Together, these findings suggest the applicability of a real-time, transcript-based MacScore for predicting ven+aza response *in vitro*.

### 3.2 BeatAML Cohort validation and preclinical validation

To validate our *in vitro* observations, we leveraged the publicly available BeatAML dataset [20], which includes molecular and pharmacologic profiling of over 900 AML patients [18], with paired RNA sequencing and *ex vivo* venetoclax sensitivity testing available for a large subset of cases. We focused on 334 patients with coupled RNA-seq data and venetoclax area under the curve (AUC, i.e. drug response across concentrations, with lower values indicating greater sensitivity and higher values indicating resistance) measurements, enabling calculation of rMS from transcriptomic data and its correlation with ex vivo drug response. We first examined single-gene associations. *BCL2* expression negatively correlated with venetoclax AUC (R² = 0.3111, *p* < 0.0001), consistent with its role in mediating sensitivity (Fig.2 A). Conversely, *MCL1* expression positively correlated with AUC (R² = 0.0799, *p* < 0.0001), suggesting its involvement in resistance (Fig. 2B). In contrast, *BCL2L1* expression showed low significant correlation with AUC (R² = 0.0176, *p* = 0.0154), implying a more limited contribution in this setting (Fig. 2C). When gene expression values were integrated into the rMS and plotted against venetoclax AUC (Fig. 2D), a significant correlation was observed (R² = 0.3021, *p* < 0.0001). These findings provide independent conceptual validation of rMacScore as a practical predictor of venetoclax sensitivity in AML patients, supporting its potential clinical applicability.

**Figure 2.**
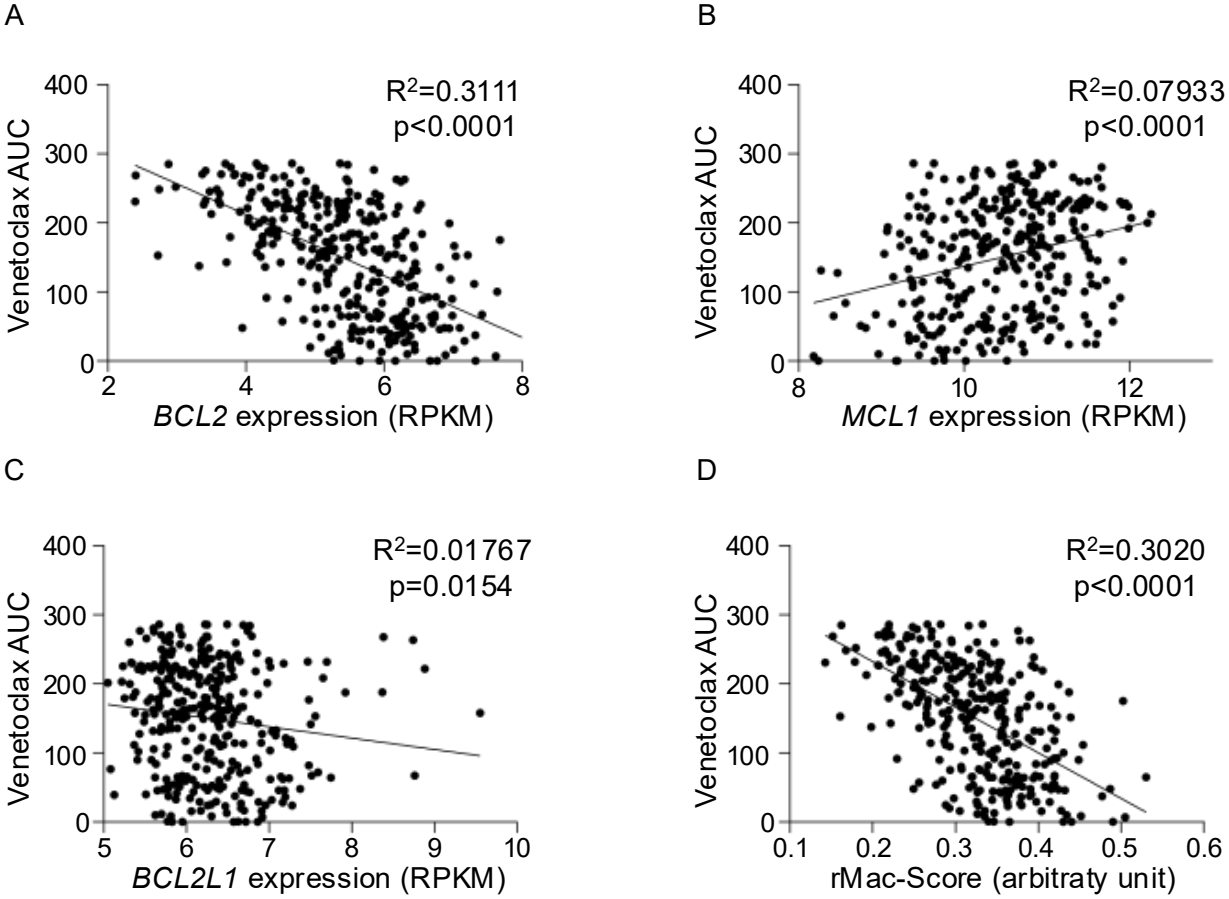
rMacScore validation in the BeatAML cohort and in preclinical settings. BCL2 (A), MCL1 (B), and BCL2L1 (C) expression plotted against venetoclax AUC for each BeatAML patients considered. D) rMacScore plotted against venetoclax AUC for each BeatAML patient considered. Correlation coefficient and p-values are shown.

### 3.3 rMS correlates with clinical response to venetoclax

So far, the rMS resulted a feasible marker of venetoclax susceptibility in *in vitro* settings. To better approximate clinical conditions, THP-1 or MV4-11 cells were diluted into healthy donor–derived peripheral blood mononuclear cells (PBMCs) to achieve disease burdens of 20% (representative of canonical threshold for AML diagnosis) or 10% (representative of diagnosis of genetic-defined AML according to ICC and WHO2022[2]), modelling venetoclax-resistant (THP-1) and sensitive (MV4-11) scenarios. Notably, rMS reliably discriminated healthy controls from resistant samples, as well as resistant from sensitive samples, allowing accurate stratification of both conditions (20% and 10%) (Figure 3A). These results underscore the robustness and potential clinical applicability of the rMS even at low blast percentages.

**Figure 3.**
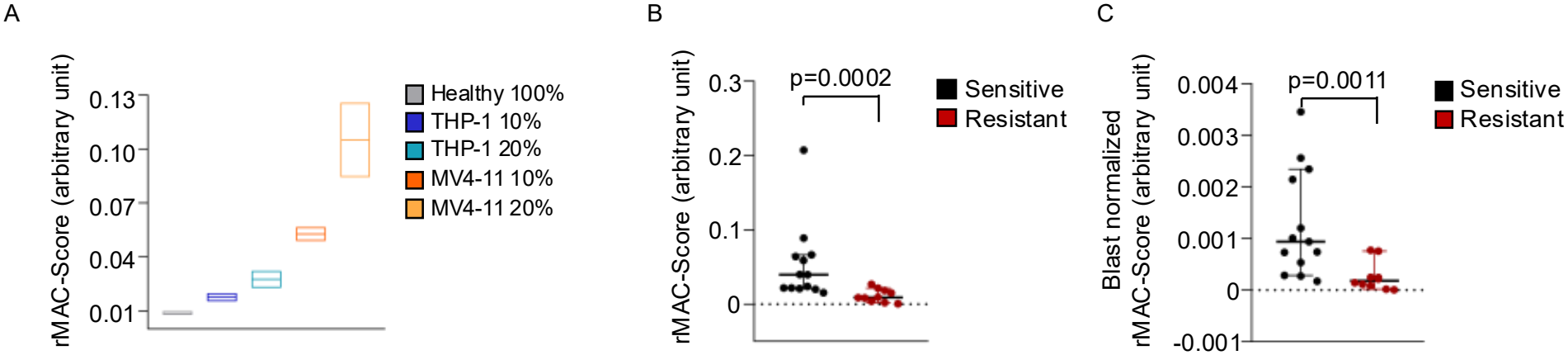
rMS correlates with clinical response to venetoclax. A) rMacScore calculated for each condition, in which the reported cell line has been diluted in PBMCs derived from healthy donor. Percentage of AML used for each condition are reported in the legend. B) rMacScore calculated using bone marrow aspirates from AML patients who were clinically sensitive or resistant to venetoclax plus HMAs treatment. C) rMacScore normalized to the percentage of blasts present at the tame of sample acquisition, stratified between sensitive and responders.

To validate this hypothesis, we retrospectively analyzed a cohort of 23 patients diagnosed with AML who received first-line treatment with a hypomethylating agent (HMA) in combination with venetoclax. Diagnostic bone marrow aspirate samples were available for RNA extraction and rMS assessment. Patient characteristics are summarized in Table 1. According to the 2024 European LeukemiaNet (ELN2024) risk classification, 55% of patients were classified as favourable risk, 25% as intermediate risk, and 20% as adverse risk.

**Table 1.** Cohort summary. Main clinical and biological characteristics of the patients, including age at diagnosis, AML subtype, ELN 2024 risk classification, treatment dosage and duration, and clinical response. CR=complete remission, PR=partial remission, NR= no remission.

| **N° of patients** |  | **23** |
|---|---|---|
| **Age at diagnosis (Mean (SD))** |  | 74.5 (5.7) |
| **AML Type N°(%)** |  |  |
|  | Primary (pAML) | 14 (61) |
|  | Secondary (sAML) | 7 (30.3) |
|  | Therapy-related (tAML) | 2 (8.7) |
| **ELN2024 N°(%)** |  |  |
|  | Favourable | 11 (48) |
|  | Intermediate | 5 (22) |
|  | Adverse | 4 (17) |
|  | NA | 3 (13) |
| **Venetoclax dosage N°(%)** |  |  |
|  | 100 mg | 15 (65) |
|  | 400 mg | 3 (13) |
|  | NA | 5(22) |
| **Venetoclax Time Days<br>(median (min-max))** |  | 18.17 (4-28) |
| **Antifungine N°(%)** |  |  |
|  | Yes | 22 (97) |
|  | No | 1 (4.3) |
| **Best Response N°(%)** |  |  |
|  | CR | 12 (52.1) |
|  | PR | 6 (26.1) |
|  | NR | 5 (21.8) |

The primary endpoint was defined as achievement of a best response of complete remission (CR) or better. Median rMS values were significantly higher in patients who achieved the primary endpoint (sensitive) compared with those who did not (resistant) (0.040 vs. 0.009, respectively; p=0.002, Figure 3B). Moreover, to exclude a disease burden effect, rMS was normalized to the bone marrow blast percentage. The difference between the two groups remained statistically significant after normalization (0.0012 vs. 0.0002, respectively; p=0.0011, Figure 3C).

### 3.4 rMS predicts AML patients’ clinical outcomes

To validate the prognostic value of rMS, we investigated the ability of rMS in predicting clinical outcomes of our cohort. The median overall survival (OS) of the entire cohort was 10 months. Patients who achieved the primary endpoint had a significantly longer median OS compared with those who did not (22.5 vs. 2.83 months, respectively; Figure 4A). Using the median rMS value as the cutoff, patients were stratified into high- and low-rMS groups. Patients with high rMS values, defined as values above the median, were significantly more likely to achieve the primary endpoint than those with low rMS values (76% vs. 10%, respectively; χ² = 10.1, p = 0.001). Notably, 90% of patients who failed to achieve the primary endpoint had low rMS values.

**Figure 4.**
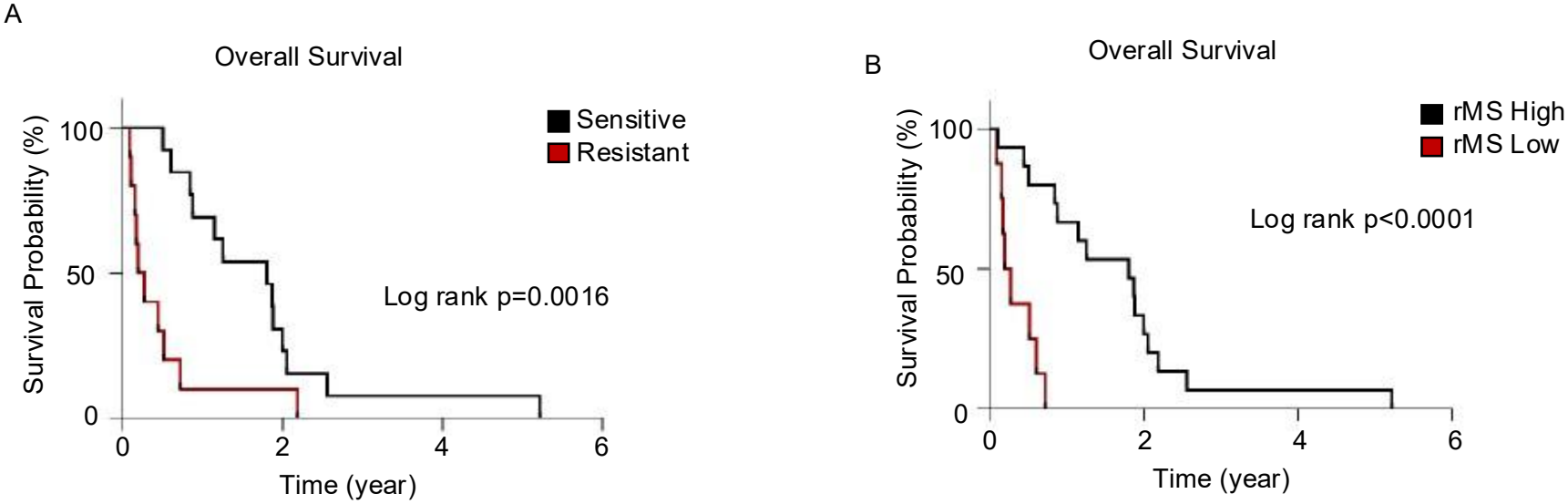
rMacScore predicts clinical outcomes. A) Kaplan Meier curve showing Overall Survival of patients stratified according to the clinical response to ven+HMAs treatment. B) Kaplan Meier curve showing Overall Survival of patients stratified according to median rMS (rMS Low = below median rMS, rMS High = above median rMS).

Consistent with these findings, rMS was also significantly associated with OS. Patients with rMS values above the median had a longer median OS compared with those with rMS values below the median (OS: 21.7 vs. 2.8 months, respectively, Figure 4B). High rMS was associated with a reduced risk of death (hazard ratio (HR), 0.39; 95% confidence interval (CI), 0.20–0.75; p = 0.005).

Finally, we investigated the distribution of rMS according to ELN2024 risk categories. Median rMS values differed significantly across the ELN2024 subgroups, with the highest values observed in patients classified as favourable risk (median rMS, 0.040), followed by intermediate-risk patients (median rMS, 0.017) and adverse-risk patients (median rMS, 0.0108; p = 0.034).

These data collectively support the clinical applicability of rMS for identifying AML patients likely to respond to venetoclax-based therapy and for predicting clinical outcomes.

## 4 Discussion

Venetoclax based regimens have revolutionized the treatment landscape for AML. The VIALE-A trial paved the way for a new therapeutic option in patient’s ineligible for intensive chemotherapy, significantly improving overall survival compared to azacitidine alone [6]. Nevertheless, primary resistance occurs in approximately one third of patients [6], while acquired resistance eventually emerges in the vast majority of patients, thereby limiting long-term therapeutic efficacy [3,5,13].

Diagnostic and monitoring strategies in AML have evolved considerably over the past two decades, now relying on a range of complementary and interdependent methodologies, including flow cytometry, PCR-based assays, and next-generation sequencing, that together enable longitudinal patient monitoring, measurable residual disease (MRD) tracking, and therapy-guiding decisions (e.g., selection of targeted inhibitors), with sensitivity reaching variant allele frequencies as low as 10⁻⁵ [10,21–27]. However, for venetoclax-based regimens specifically, molecular tools capable of predicting treatment efficacy and disease progression remain limited, representing an urgent unmet clinical need. Such tools would be especially valuable in the context of frail, unfit patients, in whom venetoclax exposure, if ultimately ineffective, may prove more burdensome than supportive or palliative care alone, delaying access to alternative management strategies. This gap underscores the need for accessible, rapidly deployable molecular predictors capable of bridging the distance between diagnosis and individualized treatment selection.

Decades of research have established the critical role of BH3-family proteins, including BCL-2, BCL-xL, and MCL-1 in mediating venetoclax response[13]. BCL-2 is the direct pharmacological target of venetoclax, while BCL-xL and MCL-1 can functionally compensate for its inhibition by sequestering the same pro-apoptotic BH3-only proteins (e.g., BAX, BAK), thereby preventing activation of the intrinsic apoptotic cascade and sustaining leukemic cell survival despite BCL-2 blockade.

Recently, Waclawiczek et al. introduced the MacScore, a flow cytometry–based composite ratio of these proteins that showed a strong association with venetoclax sensitivity and clinical outcomes[14]. Although extremely elegant and informative, this approach depends on complex FACS analyses, labour intensive procedures, and freshly available samples, constraining its routine clinical use. By contrast, RT-PCR offers sensitive detection, rapid turnaround, and greater flexibility, allowing analysis of archival or non-fresh RNA specimens routinely generated for other clinical applications (e.g., mutational status assessment) [21].

Here, we present a revised approach based on quantitative gene expression analysis. Our RT-qPCR–derived MacScore (rMS) recapitulated the ability of the original MacScore to discriminate venetoclax-sensitive and -resistant cells and correlated with venetoclax sensitivity across *in vitro* AML models, enabling clear stratification of resistant and sensitive cell lines. As a proof of principle for clinical translation, we further validated rMS using the publicly available BeatAML dataset, which includes paired RNA-seq and *ex vivo* venetoclax sensitivity data. rMS showed a robust correlation with venetoclax AUC, supporting the use of transcriptional analysis as an approximation of BH3-domain–containing protein abundance and as a predictor of patient susceptibility to venetoclax treatment.

Of note, this cross-platform comparison should be interpreted as a conceptual, rather than a direct technical, validation of rMS. RNA-seq–derived RPKM values from the BeatAML platform and RT-PCR–derived ΔCT measurements differ substantially in dynamic range, normalization strategy, and sensitivity to low-abundance transcripts, and were furthermore generated from distinct cellular inputs (CD34⁺-enriched blasts versus unsorted mononuclear cells). Rather than undermining the biological premise of rMS, the persistence of a significant correlation across such divergent platforms and cell populations reinforces the robustness of the underlying *BCL2*/*BCL2L1*/*MCL1* transcriptional signature, while highlighting the value of a dedicated bridging study to harmonize platform-specific thresholds ahead of prospective clinical use.

Moreover, we mimicked physiological patient conditions by diluting tumor cell lines into healthy PBMCs to recapitulate variable disease burden (using a 20% blast threshold for conventional AML diagnosis, and 10% for non-conventional presentations such as *NPM1c*-mutated AML [2]). This approach demonstrated that our method retains the ability to detect and distinguish venetoclax-sensitive from resistant samples even under clinically relevant dilution conditions, effectively discriminating between resistant and sensitive cell populations at disease burdens comparable to those encountered in clinical practice.

Finally, we retrospectively validated rMS in a cohort of venetoclax-treated AML patients, confirming its clinical applicability: patients not achieving complete remission showed significantly decreased rMS levels. Moreover, cohort stratification by rMS revealed improved OS and EFS in rMS-high patients, indicating greater treatment sensitivity. This finding is particularly noteworthy, as it suggests that rMS may predict long-term clinical outcome (OS, EFS) more robustly than conventional response criteria alone (e.g., CR/CRi), a distinction that may prove clinically meaningful, since a subset of patients who do not achieve an early response can nonetheless go on to experience more favourable long-term survival than early responders, a dynamic that standard response criteria alone may fail to capture.

Notably, our results were obtained using RNA from unsorted, non-enriched PBMCs, in contrast to datasets such as BeatAML (CD34⁺-enriched cells[20]) or the original Waclawiczek et al. cohort (CD34⁺ leukemic stem cells[14]), suggesting that rMS assessment may be feasible without cell enrichment steps. This aspect is particularly relevant for CD34⁻ AML subtypes (e.g., *NPM1*-mutated AML), in which conventional enrichment strategies may be ineffective[28].

Although *BCL2L1* (BCL-xL) expression showed only a modest correlation with venetoclax sensitivity in the BeatAML dataset, we chose to retain it within the rMS formula. This decision is supported by evidence that specific AML subtypes, such as acute erythroid/megakaryoblastic leukemia [16] depend on BCL-xL to evade venetoclax-induced apoptosis [15]. Extending rMS validation to this specific disease subtype would be of considerable interest; however, this was not possible in the present study due to limited representation of this subgroup within the BeatAML cohort and the lack of corresponding clinical samples. Nonetheless, the observation that K562 cells, characterized by involvement into the megakaryocytic/erythroid lineage, express high levels of both *BCL2L1* transcript and BCL-xL protein is consistent with this lineage commitment [16,29], further supporting the inclusion of *BCL2L1* within our formula as relevant to predicting venetoclax resistance in this context.

Several aspects still warrant further investigation, including isoform-specific assessment of *BCL2L1* to distinguish BCL-xL from the pro-apoptotic BCL-xS variant, and integration with established clinical and molecular risk-stratification models in a bigger and more detailed stratification cohort. Such refinements may be particularly important for high-risk patients, who may remain clinically resistant despite elevated rMS values, and could further enhance the accuracy and clinical utility of rMacScore.

Taken together, our findings support rMacScore as a rapid, accessible, and clinically translatable tool for predicting venetoclax response, with the potential to guide personalized therapeutic strategies in AML.

## Declarations

### Ethics Approval and Patient Consent Statement

The study was conducted in accordance with the Declaration of Helsinki, and approved by the “Comitato Etico Territoriale Interaziendale AOU Città della Salute e della Scienza di Torino (protocol n°0080602, protocol code 226/2024, date of approval 17/06/2024).

### Author Contributions

Conceptualization: D.C., A.Fe.; Methodology: A.Fe., R.V., A.D., C.P..; Validation: B.Y., R.D., G.F., J.U.; Formal analysis: A.Fe., A.Fr., A.S.; Resources: D.C.; Data curation: B.P., C.F., S.R.; Supervision: G.S., M.N., M.G., M.R., V.G., G.D.R.; Writing: A.Fe., A.Fr., A.S., D.C.

## References

1. Pelcovits A, Niroula R. Acute Myeloid Leukemia: A Review. R I Med J 2013. 2020;103:38–40.

2 Park HS. What is new in acute myeloid leukemia classification? Blood Res. 2024;59:15. 10.1007/s44313-024-00016-8

3. Kantarjian H, Borthakur G, Daver N, DiNardo CD, Issa G, Jabbour E, et al. Current status and research directions in acute myeloid leukemia. Blood Cancer J. Nature Publishing Group; 2024;14:163. 10.1038/s41408-024-01143-2

4. De Kouchkovsky I, Abdul-Hay M. ‘Acute myeloid leukemia: a comprehensive review and 2016 update’. Blood Cancer J. Nature Publishing Group; 2016;6:e441–e441. 10.1038/bcj.2016.50

5. Döhner H, Pratz KW, DiNardo CD, Wei AH, Jonas BA, Pullarkat VA, et al. Genetic risk stratification and outcomes among treatment-naive patients with AML treated with venetoclax and azacitidine. Blood. 2024;144:2211–22. 10.1182/blood.2024024944

6. DiNardo CD, Jonas BA, Pullarkat V, Thirman MJ, Garcia JS, Wei AH, et al. Azacitidine and Venetoclax in Previously Untreated Acute Myeloid Leukemia. N Engl J Med [Internet]. Massachusetts Medical Society; 2020 [cited 2025 Sept 3]; 10.1056/NEJMoa2012971

7. Carter JL, Su Y, Qiao X, Zhao J, Wang G, Howard M, et al. Acquired resistance to venetoclax plus azacitidine in acute myeloid leukemia: In vitro models and mechanisms. Biochem Pharmacol. 2023;216:115759. 10.1016/j.bcp.2023.115759

8. Garciaz S, Hospital M-A, Collette Y, Vey N. Venetoclax Resistance in Acute Myeloid Leukemia. Cancers. Multidisciplinary Digital Publishing Institute; 2024;16:1091. 10.3390/cancers16061091

9. Maffeo B, Panuzzo C, Moraca A, Cilloni D. A Leukemic Target with a Thousand Faces: The Mitochondria. Int J Mol Sci. Multidisciplinary Digital Publishing Institute; 2023;24:13069. 10.3390/ijms241713069

10. Ferrando A, Umurungi J, Danzero AC, Frolli A, Vacca R, Savi A, et al. Clonal Dynamics of FLT3-ITD from Diagnosis to Relapse: Ultra-Sensitive Patient-Specific Monitoring by ddPCR. Int J Mol Sci. Multidisciplinary Digital Publishing Institute; 2026;27:2481. 10.3390/ijms27052481

11. Jin D, He J, Chen H, Wu W, Han X, Le J, et al. Impact of monocytic differentiation on acute myeloid leukemia patients treated with venetoclax and hypomethylating agents. Cancer Med. 2024;13:e7378. 10.1002/cam4.7378

12. Pei S, Pollyea DA, Gustafson A, Stevens BM, Minhajuddin M, Fu R, et al. Monocytic Subclones Confer Resistance to Venetoclax-Based Therapy in Patients with Acute Myeloid Leukemia. Cancer Discov. 2020;10:536–51. 10.1158/2159-8290.CD-19-0710

13. Nwosu GO, Ross DM, Powell JA, Pitson SM. Venetoclax therapy and emerging resistance mechanisms in acute myeloid leukaemia. Cell Death Dis. Nature Publishing Group; 2024;15:413. 10.1038/s41419-024-06810-7

14. Waclawiczek A, Leppä A-M, Renders S, Stumpf K, Reyneri C, Betz B, et al. Combinatorial BCL2 Family Expression in Acute Myeloid Leukemia Stem Cells Predicts Clinical Response to Azacitidine/Venetoclax. Cancer Discov. 2023;13:1408–27. 10.1158/2159-8290.CD-22-0939

15. Cilloni D, Ferrando A, Frassoni F. Targeting BCL-xL in Myeloid Malignancies: From Inhibitors to PROTAC. J Cell Mol Med. John Wiley & Sons, Ltd; 2026;30:e71036. 10.1111/jcmm.71036

16. Kuusanmäki H, Dufva O, Vähä-Koskela M, Leppä A-M, Huuhtanen J, Vänttinen I, et al. Erythroid/megakaryocytic differentiation confers BCL-XL dependency and venetoclax resistance in acute myeloid leukemia. Blood. 2023;141:1610–25. 10.1182/blood.2021011094

17. Ferrando A, Giaquinto M, Napolitano LMR, Canarutto G, Framarini A, Gambelli A, et al. SFPQ directs histone H3.3 deposition to R-loops in DNA repeats to protect genome stability. Nat Commun. Nature Publishing Group; 2026;17:3151. 10.1038/s41467-026-69479-w

18. Bottomly D, Long N, Schultz AR, Kurtz SE, Tognon CE, Johnson K, et al. Integrative analysis of drug response and clinical outcome in acute myeloid leukemia. Cancer Cell. 2022;40:850–864.e9. 10.1016/j.ccell.2022.07.002

19. Carter JL, Su Y, Qiao X, Zhao J, Wang G, Howard M, et al. Acquired resistance to venetoclax plus azacitidine in acute myeloid leukemia: In vitro models and mechanisms. Biochem Pharmacol. 2023;216:115759. 10.1016/j.bcp.2023.115759

20. Tyner JW, Tognon CE, Bottomly D, Wilmot B, Kurtz SE, Savage SL, et al. Functional genomic landscape of acute myeloid leukaemia. Nature. Nature Publishing Group; 2018;562:526–31. 10.1038/s41586-018-0623-z

21. Ferrando A, Bonuomo V, Savi A, Cilloni D. Ultra-Sensitive Mutation Detection Technology in Myeloid Neoplasms: New Tools for Patient Monitoring. J Clin Med [Internet]. publisher; 2026 [cited 2026 Feb 20];15. 10.3390/jcm15030998

22. Ally F, Chen X. Acute Myeloid Leukemia: Diagnosis and Evaluation by Flow Cytometry. Cancers. 2024;16:3855. 10.3390/cancers16223855

23. Duchstein L, Sloane HS, Fredebohm J, Ryder M. Ultrasensitive Measurable Residual Disease (MRD) Detection in Acute Myeloid Leukemia (AML) Using a Targeted Next Generation Sequencing (NGS) Panel. Blood. 2020;136:27–8. 10.1182/blood-2020-140016

24. Heuser M, Freeman SD, Ossenkoppele GJ, Buccisano F, Hourigan CS, Ngai LL, et al. 2021 Update on MRD in acute myeloid leukemia: a consensus document from the European LeukemiaNet MRD Working Party. Blood. 2021;138:2753–67. 10.1182/blood.2021013626

25. Meddi E, Savi A, Moretti F, Mallegni F, Palmieri R, Paterno G, et al. Measurable Residual Disease (MRD) as a Surrogate Efficacy-Response Biomarker in AML. Int J Mol Sci. Multidisciplinary Digital Publishing Institute; 2023;24:3062. 10.3390/ijms24043062

26. Schuurhuis GJ, Heuser M, Freeman S, Béné M-C, Buccisano F, Cloos J, et al. Minimal/measurable residual disease in AML: a consensus document from the European LeukemiaNet MRD Working Party. Blood. 2018;131:1275–91. 10.1182/blood-2017-09-801498

27. Panuzzo C, Jovanovski A, Ali MS, Cilloni D, Pergolizzi B. Revealing the Mysteries of Acute Myeloid Leukemia: From Quantitative PCR through Next-Generation Sequencing and Systemic Metabolomic Profiling. J Clin Med. Multidisciplinary Digital Publishing Institute; 2022;11:483. 10.3390/jcm11030483

28. Mason EF, Hasserjian RP, Aggarwal N, Seegmiller AC, Pozdnyakova O. Blast phenotype and comutations in acute myeloid leukemia with mutated NPM1 influence disease biology and outcome. Blood Adv. 2019;3:3322–32. 10.1182/bloodadvances.2019000328

29. Terui Y, Furukawa Y, Kikuchi J, Iwase S, Hatake K, Miura Y. Bcl-x is a regulatory factor of apoptosis and differentiation in megakaryocytic lineage cells. Exp Hematol. 1998;26:236–44.

